# R139C Triggers Long-Range Destabilization of NUDT15

**DOI:** 10.64898/2026.12.14.770092

**Authors:** Takuma Matsushita, Kazuki Niioka, Nur Syatila Ab Ghani, Yoichi Kurumida, Yutaka Saito, Mitsuru Okuwaki, Shinji Iida

## Abstract

NUDT15 is a thiopurine-metabolizing enzyme whose loss-of-function variants are strongly associated with thiopurine-induced toxicity. Among these variants, R139C is clinically important because it markedly reduces NUDT15 stability and function; however, the molecular mechanism underlying this destabilization remains incompletely understood. Here, we combined biochemical experiments with atomistic molecular dynamics simulations to investigate how the R139C mutation perturbs the structure and activity of dimeric NUDT15. Thermal shift assays showed that R139C had a substantially lower melting temperature than the wild type (WT). Enzymatic activity assays further revealed that WT and R139C exhibited comparable activity at 37°C, whereas R139C showed progressively reduced activity relative to WT at elevated temperatures. To characterize the structural origin of this temperature-dependent loss of function, we performed MD simulations using a dimeric NUDT15 model. Comparison with monomeric simulations showed that the dimeric state more appropriately preserved the structural stability of NUDT15. Contact analysis revealed that the R139C mutation disrupted not only local interactions involving residue 139 but also interactions among residues located around the active-site scaffold and spatially distant from the mutation site. Consistently, active-site RMSD analysis showed greater structural perturbation in R139C at elevated temperature, particularly in heavy-atom conformations that reflect side-chain rearrangements. These results suggest that R139C induces long-range structural perturbations that destabilize the active site and thereby contribute to the temperature-dependent reduction in enzymatic activity. Our findings provide an atomistic framework for understanding how the clinically important R139C variant compromises the structural stability and function of NUDT15.

## Introduction

NUDT15, also known as MTH2, is a member of the NUDIX hydrolase superfamily.^1^ Although NUDIX enzymes are generally involved in the hydrolysis of potentially harmful nucleotide metabolites^2^, the intrinsic physiological role of NUDT15 remains incompletely understood. Previous studies initially suggested that NUDT15 contributes to the degradation of oxidized nucleotides; however, subsequent biochemical analyses showed that its activity toward such substrates is relatively weak.^2^ In contrast, NUDT15 is now well established as an important determinant of thiopurine drug metabolism.^3^

Thiopurine drugs, including azathioprine and 6-mercaptopurine, are widely used for the treatment of inflammatory bowel disease, acute lymphoblastic leukemia, and autoimmune disorders.^3^ These drugs are converted through multistep metabolic pathways into active thioguanine nucleotide metabolites, including 6-thio-GTP and 6-thio-dGTP (**Figure 1**). These metabolites can be incorporated into nucleic acids and thereby exert cytotoxic and immunosuppressive effects. NUDT15 hydrolyzes these active thioguanine triphosphates to their corresponding monophosphate forms, thereby limiting their intracellular accumulation and toxicity. ^2,3^ Consequently, loss-of-function variants of NUDT15 can markedly increase sensitivity to thiopurine treatment.

**Figure 1.**
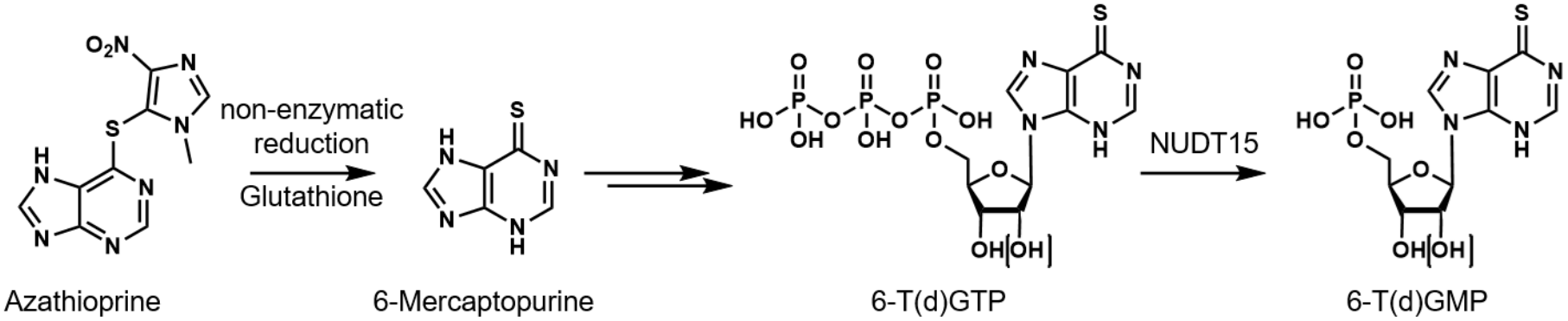
Metabolic pathway of azathioprine in vivo.

Among the clinically relevant NUDT15 variants, R139C is particularly important and is frequently observed in East Asian populations.^4^ The R139C substitution has been associated with reduced protein stability and impaired enzymatic function, which can lead to severe thiopurine-related adverse effects, including myelosuppression and alopecia. Although previous biochemical and computational studies have examined the structural consequences of R139C, the molecular mechanism by which this substitution destabilizes NUDT15 remains incompletely understood.

Molecular dynamics (MD) simulations provide a powerful approach for investigating mutation-induced structural changes at atomic resolution. Previous MD studies of NUDT15 variants, including R139C, have provided important insights into altered protein conformation and dynamics.^5,6^ However, these studies have mainly focused on monomeric models. This is a potential limitation because crystallographic and biochemical studies indicate that NUDT15 functions as a dimer, and intermolecular interactions at the dimer interface may contribute substantially to its structural stability and dynamics.^2^ Therefore, a dimeric model may be required to fully characterize the structural consequences of the R139C mutation.

In this study, we combined biochemical experiments with atomistic MD simulations of dimeric NUDT15 to investigate the molecular basis of R139C-induced destabilization. We first examined the temperature dependence of enzymatic activity and thermal stability of WT and R139C NUDT15. We then evaluated the suitability of the force field and dimeric simulation model before analyzing mutation-induced changes in residue–residue contacts and active-site stability. Our results reveal that R139C induces long-range structural perturbations that extend beyond the mutation site and are associated with destabilization of the active site at elevated temperature. These findings provide a molecular framework for understanding how the R139C variant compromises the structural stability and enzymatic function of NUDT15.

## Materials and Methods

### Structure preparation of NUDT15

The crystal structure of human NUDT15 was obtained from the Protein Data Bank (PDB ID: 5BON).^2^ Although the deposited structure contains eight protein chains, chains A and B were extracted to construct the dimeric simulation system. Crystallographic Mg ions, which are required for enzymatic activity, were retained. Because terminal residues were missing from the crystal structure, the N-terminus was capped with an acetyl group (ACE), whereas the C-terminus was modeled as a negatively charged carboxylate group. The R139C mutant structure was generated from the WT structure using the Mutagenesis Wizard in PyMOL.^7^

### System setup and force field parameters

All molecular dynamics simulations were performed using the GROMACS 2022.5 software package.^8,9^ To select an appropriate force field for the NUDT15 system, MD simulations were conducted using two widely used protein force fields: AMBER ff99SB-ILDN^10^ and CHARMM36m^11^.

For the AMBER-based simulations, non-bonded interactions were calculated using a cutoff of 1.0 nm, and long-range dispersion corrections for energy and pressure were applied. Water molecules were modeled using the TIP3P model^12^. For the CHARMM-based simulations, non-bonded interactions were calculated with a cutoff of 1.2 nm, and van der Waals interactions were smoothly switched off between 1.0 and 1.2 nm using a force-switching function. Water molecules were modeled using the CHARMM-modified TIP3P model^11^. In all systems, the protein was centered in a dodecahedral box with a minimum distance of 1.2 nm from the box edges. The systems were solvated and neutralized with sodium (Na^+^) and chloride (Cl^−^) ions, with the ionic strength adjusted to 0.1 M.

### Simulation protocol for both force-field setups

The simulation protocol was identical for both force fields. The potential energy was minimized using the steepest descent algorithm until the maximum force was less than 500 kJ mol^−1^ nm^−1^. The systems were then equilibrated in two phases with position restraints applied to the protein heavy atoms. First, a 100-ps simulation was performed in the canonical (NVT) ensemble to stabilize the temperature at 300 K using the V-rescale thermostat^13^. Velocities were generated from a Maxwell distribution at 300 K. Subsequently, the systems were equilibrated in the isothermal-isobaric (NPT) ensemble for 500 ps. The pressure was maintained at 1.0 bar using the C-rescale barostat with isotropic coupling (time constant = 2.0 ps)^14^. Long-range electrostatic interactions were treated using the Particle Mesh Ewald method^15^. Bond lengths involving hydrogen atoms were constrained using the LINCS algorithm^16^, allowing for an integration time step of 2 fs. Production runs were performed for 500 ns for each system in the NPT ensemble without position restraints, under the same temperature and pressure coupling schemes. Trajectory coordinates were saved every 10 ps, and frames sampled at 200-ps intervals were used for the analyses described below. For each system, ten independent runs were performed.

### Force Field Selection

To validate the accuracy of the force fields, the Root Mean Square Fluctuation (RMSF) of the backbone of the protein was calculated for both AMBER- and CHARMM-based simulations. The RMSFs were compared with the crystallographic B-factors of the reference structure (PDB ID: 5BON).^2^ The trajectory from 100 to 500 ns was analyzed to ensure the systems were equilibrated, and fluctuations were calculated relative to the average structure derived from the same interval. Based on the better agreement with the experimental B-factors (**Figure S1**), the CHARMM-based simulation was selected for the subsequent comparative analyses.

### Conformational sampling consistency

Conformational sampling was assessed by calculating the Jensen-Shannon (JS) distance between distributions projected onto principal-component (PC) space (Table S2). The natural logarithm was used in the JS-distance calculation. PCA was performed using the Cα atoms of residues surrounding the Mg-binding site. Specifically, the Cα atoms of residues containing at least one heavy atom within 5.0 Å of an Mg ion were selected: Gly47, Gly48, Glu63, Glu66, Glu67, Glu113, and Lys116. These residues define the local environment of the NUDT15 active site; thus, the analysis was designed to evaluate conformational sampling of the active-site backbone region. To assess the reproducibility of conformational sampling across trajectories, five of the ten trajectories were selected and compared with the remaining five. This procedure was performed for all possible combinations, and the JS distance was calculated for each comparison.

### Root-mean-square deviation (RMSD)

Root-mean square deviation around the Mg-binding sites of WT and R139C NUDT15 were quantified using MDAnalysis.^17,18^ Ten independent trajectories were analyzed separately at 298 and 350 K. A common WT reference structure from PDB 5BON was used for all comparisons.

Conformational dynamics of monomeric NUDT15 simulated at 300 K were compared with those of the corresponding protomer in the WT dimer simulated at 298 K. Chain A and chain B were analyzed separately: the chain A monomer was compared with chain A of the WT dimer, and the chain B monomer was compared with chain B of the WT dimer. Ten independently generated trajectories were analyzed for each state and chain. The analyzed interval extended from 100 to 500 ns of each trajectory. Thus, each chain-specific comparison comprised ten monomer trajectories and ten dimer trajectories.

For each protomer, the analyzed residue set comprised protein residues containing at least one atom within 5.0 Å of the corresponding Mg ion in the reference structure. This selection yielded Gly47, Gly48, Glu63, Glu66, Glu67, Glu113, and Lys116 in both protomers and was held fixed throughout the analysis. Two atom selections were evaluated: backbone atoms (N, Cα, C, and O; 28 atoms per site) and protein heavy atoms (53 atoms per site). Mg ions were used to define the residue sets but were excluded from RMSD calculations.

RMSD values were averaged over the analyzed frames of each trajectory, yielding ten independent trajectory means per computational system at each temperature. WT and R139C were compared using two-sided Welch’s t-tests for Chain A(C1) backbone, Chain A (C1) heavy-atom, Chain B (denoted by C2) backbone, and Chain B (denoted by C2) heavy-atom RMSD. The four p values within each temperature were adjusted using the Benjamini–Hochberg procedure, with an adjusted p-value (q<0.05) considered statistically significant. The same procedure was applied to the comparison between the monomer and the WT dimer chains.

### Contact analysis

Contact analysis was also performed with MDAnalysis.^17,18^ Terminal caps and hydrogen atoms were excluded. A residue pair was classified as being in contact in each frame when the minimum distance between any pair of non-hydrogen atoms in the two residues was no greater than 4.5 Å, which is the default value in MDAnalysis. Self-contacts and intrachain contacts between residues separated by three or fewer sequence positions were excluded. Interprotomer contacts were retained in complete-dimer analyses.

For each trajectory and residue pair, contact occupancy was defined by 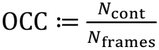, where *N*_frames_ is the number of analyzed frames and *N*_cont_ is the number of the frames in which the contact was present. The occupancies were first calculated independently for each trajectory and then averaged across the ten trajectories in each group. Mutation-associated differences were defined as ΔOCC_WT−R139C,300_(*p*) *≔* OCC_R139C_(*p*) – OCC_WT_(*p*) for each residue pair *p* . Positive values therefore indicate contacts enriched in R139C. Temperature response on the occupancy for each residue pair was defined by

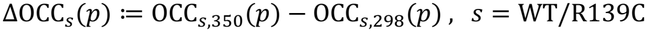

ΔOCC_*s*_(*p*) < 0 and ΔOCC_*s*_(*p*) > 0 indicate contact disruption and retained contact at 350K, respectively.

### Protein purification

E. coli BL21 cells transformed with pGEX-6P-1-NUDT15 (WT or R139C variant) were cultured at 37°C until the optical density at 600 nm (OD_600_) reached 0.5. Protein expression was induced by the addition of 1 mM isopropyl β-D-1-thiogalactopyranoside (IPTG), followed by incubation at 16°C for 16 h. Cells were harvested by centrifugation and resuspended in lysis buffer containing 50 mM Tris-HCl (pH 7.9), 150 mM NaCl, 0.1% Triton X-100, 1 mM dithiothreitol (DTT), 1 mM EDTA, and 1 mM phenylmethanesulfonyl fluoride (PMSF). The cells were lysed by sonication, and the lysate was clarified by centrifugation. The supernatant was incubated with Glutathione Sepharose 4 Fast Flow resin (Cytiva) to capture the GST-tagged NUDT15. After the resin was washed with buffer containing 50 mM Tris-HCl (pH 7.9), 500 mM NaCl, 0.1% Triton X-100, 1 mM DTT, 1 mM EDTA, and 1 mM PMSF, the resin-bound protein was treated with PreScission Protease (Cytiva) in the same buffer at 4°C for 16 h to cleave the GST tag and release the NUDT15 protein. The eluted NUDT15 was subsequently dialyzed against buffer containing 20 mM HEPES (pH 8.0), 150 mM NaCl, and 10% glycerol for 4 h. Protein concentrations were determined by SDS-PAGE using bovine serum albumin (BSA) as a standard, and band intensities were quantified using ImageJ software after Coomassie Brilliant Blue (CBB) staining.

### Enzymatic assays for NUDT15

Enzymatic reactions were performed in assay buffer containing 50 mM Tris-HCl (pH 7.9), 40 mM NaCl, 10 mM MgCl_2_, 1 mM DTT, and 0.01% Triton X-100. NUDT15 WT or R139C variant (3 ng) was incubated with 6-thio-GTP (50 *µ*M) at 37°C, 42°C, 46°C, and 50°C for 10 min. Negative controls were conducted in the absence of NUDT15 in assay buffer containing 6-thio-GTP. Reactions were terminated by heating at 95°C for 10 min. After the addition of 2’-deoxycytidine-13C_9_,15N_3_-5’-monophosphate disodium salt as an internal standard, samples were subjected to LC–MS/MS analysis to quantify 6-thio-GTP, 6-thio-GDP, and 6-thio-GMP. Assays were performed in triplicate using independently prepared reaction mixtures from the same protein preparation.

### LC-MS/MS analysis

The analysis was performed as previously described by Okamoto et al..^19^ The mass transitions and optimized parameters for 6-thio-GTP, 6-thio-GDP, 6-thio-GMP, and the internal standard (2′-deoxycytidine-13C_9_,15N_3_-5′-monophosphate disodium salt) are summarized in Table 1.

**Table 1.** Summary of LC-MS/MS analysis.

| **Analyte** | **Transition (m/z)** | **Collision Energy (V)** | **Cone Voltage (V)** |
|---|---|---|---|
| 6-thio-GTP | 539.90 → 168.19 | 28 | 42 |
| 6-thio-GDP | 460.00 → 168.16 | 16 | 32 |
| 6-thio-GMP | 380.00 → 168.16 | 24 | 28 |
| Internal standard* | 320.00 → 119.00 | 10 | 22 |

\*2′-deoxycytidine-13C<sub>9</sub>,15N<sub>3</sub>-5′-monophosphate disodium salt

### Thermal shift assay

Protein thermal shift assays were performed following the manufacturer’s protocol (Bio-Rad Laboratories). Each reaction mixture contained 1000 ng of NUDT15 (WT or R139C variant) in assay buffer (20 mM HEPES (pH 8.0), 150 mM NaCl, 5 mM MgCl_2_, and 10% glycerol) supplemented with SYPRO Orange dye (Thermo Fisher Scientific) at a final concentration of 5×. Negative controls consisted of assay buffer and SYPRO Orange dye in the absence of NUDT15 protein. Fluorescence measurements were performed using a CFX Real-Time PCR System (Bio-Rad). The temperature was increased from 25°C to 65°C at a rate of 0.5°C/min, with fluorescence intensity recorded at 1-min intervals. Melting temperatures (Tm) were determined using CFX Maestro software (Bio-Rad). Assays were performed in duplicate using independently prepared reaction mixtures from the same protein preparation, with each sample measured in quadruplicate.

## Results and Discussion

### The enzymatic assay of NUDT15

We conducted enzymatic activity assays under high-temperature conditions. First, the WT and the R139C variant were purified. SDS-PAGE analysis confirmed that both proteins were obtained with high purity (**Figure 2a**). Next, activity assays were performed at four different temperatures: 37, 42, 46, and 50°C (**Figure 2b**).

**Figure 2.**
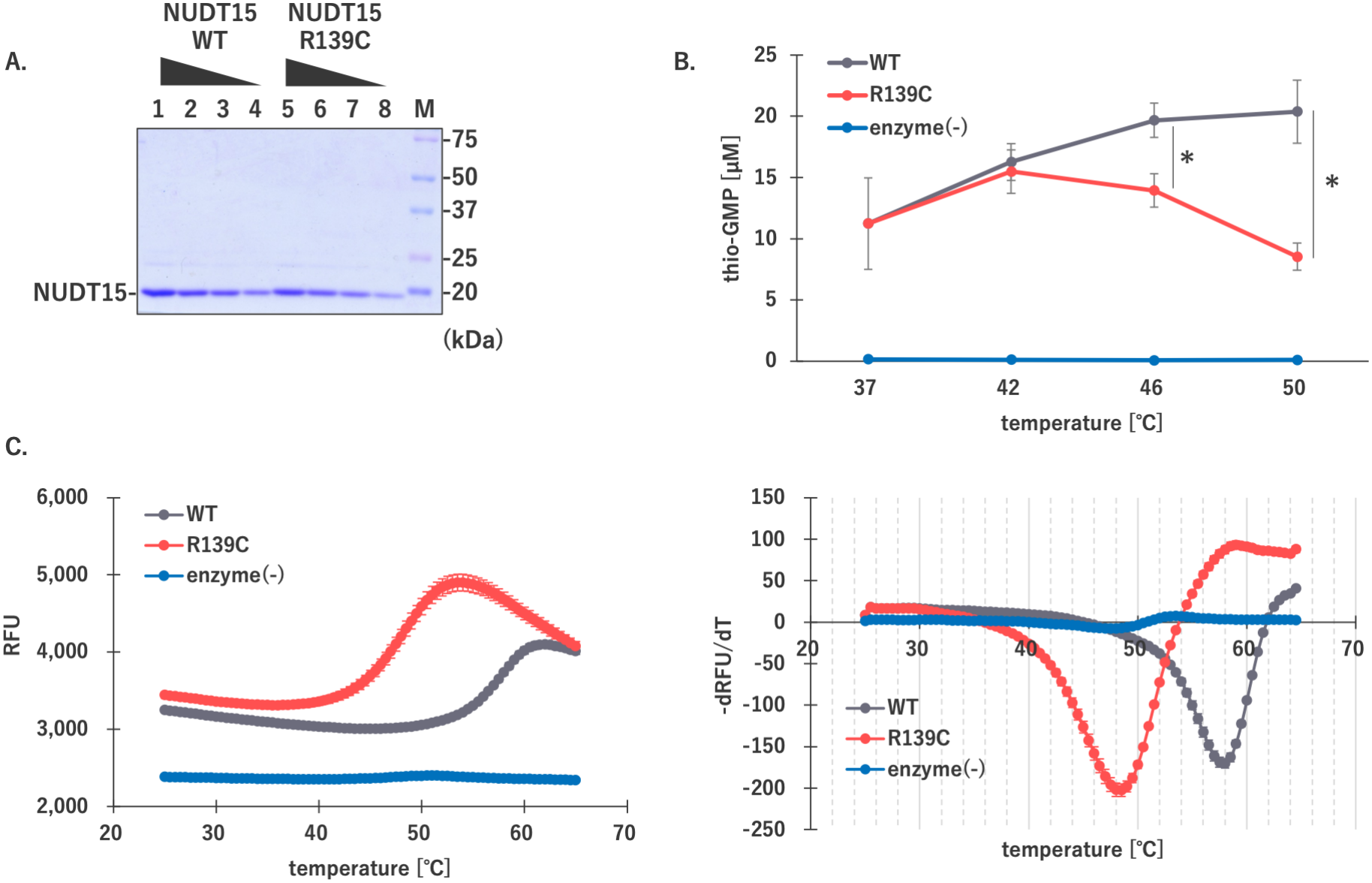
A. SDS-PAGE analysis of purified NUDT15 WT (1600, 1200, 800, and 400 ng) and R139C (1200, 900, 600, and 300 ng) proteins visualized by CBB staining. M, molecular weight markers; sizes are indicated on the right. B. Enzymatic activity of WT and R139C proteins at the indicated temperatures, expressed as the concentration of 6-thio-GMP produced. Data are means ± SEM of triplicate experiments. P < 0.05, Student’s t-test. C. Thermal stability of WT and R139C proteins assessed by fluorescence (left) and corresponding first-derivative melting curves [−d(RFU)/dT] (right). Data are means ± SEM of eight measurements from two experiments.

At 37°C, little difference in enzymatic activity was observed between the WT and the R139C variant (**Figure 2b**). In contrast, at 42°C, the activity of the WT was slightly higher than that of R139C (**Figure 2b**). Furthermore, at 46°C and 50°C, the WT clearly exhibited higher activity than the R139C variant (**Figure 2b**). In addition, the enzymatic activity of the WT increased as the temperature rose, and at 50°C, its activity was approximately twofold higher than that at 37°C (**Figure 2b**). To further investigate the thermal stability of the WT, a thermal shift assay was performed (**Figure 2c**). The results showed that most of the WT protein remained stable without significant denaturation even at temperatures above 50°C (**Figure 2c**).

On the other hand, although the R139C variant showed higher activity at 42°C than at 37°C, its activity decreased at 46°C compared with that at 42°C (**Figure 2b**). Moreover, at 50°C, the activity of R139C dropped below the level observed at 37°C (**Figure 2b**). These results suggest that the R139C variant becomes unstable under high-temperature conditions. Consistent with this observation, measurement of the melting temperature of R139C revealed that protein denaturation occurred at approximately 45–50°C, which was in good agreement with the results of the activity assays (**Figure 2c**).

The manifestation of a clinical phenotype suggests that functional differences arise even at physiological temperatures. One possible explanation is that the protein is destabilized by non-specific interactions with other cellular proteins, given that the intracellular environment differs considerably from the conditions under which purified proteins are studied in vitro.

### Selection of an appropriate force field

To clarify how the R139C mutation induces structural instability in NUDT15 and reduces enzymatic activity, we performed all-atom molecular dynamics simulations. Because the choice of protein force field can substantially affect the accuracy of the sampled conformational ensemble, we first evaluated two widely used force fields, Amber ff99SB-ILDN and CHARMM36m, based on the number of interatomic contacts and the correlation between simulated RMSF values and experimental B-factors.

We first compared the number of interatomic native contacts. A previous MD simulation study of Variable domain of Heavy chain of Heavy-chain-only (VHH) antibodies reported that a simulation temperature of 300 K provided insufficient thermal stress, whereas 500 K imposed excessive stress and resulted in a loss of correlation with experimental stability data.^20^ In contrast, at 400 K, a strong correlation was observed between melting temperature and the number of contacts.^20^ Based on this observation, we analyzed native contacts on the reference structure (PDB ID: 5BON) at 400 K using the procedure as that reported in the previous study.^20^ For both force fields, no clear difference in the number of contacts was observed between WT and R139C in terms of the number of contacts. Nevertheless, Amber ff99SB-ILDN yielded slightly fewer contacts for WT than for R139C (Table S1), whereas CHARMM36m yielded slightly more contacts for WT than for R139C (Table S1). The trend observed with CHARMM36m would be consistent with our experimental observation that R139C is less stable than WT.

We next evaluated the agreement between the simulated root mean square fluctuations (RMSFs) and crystallographic B-factors. For each force field, we performed 500-ns simulations and calculated Spearman’s rank correlation coefficients between the simulated RMSFs and the experimental B-factors. For Amber ff99SB-ILDN, the correlation coefficients were 0.711 for chain A and 0.724 for chain B; CHARMM36m showed slightly higher correlations, with coefficients of 0.746 for chain A and 0.733 for chain B (**Figure S1**).

Taken together, these results indicate that CHARMM36m provides a better description of the structural properties of the NUDT15 system than Amber ff99SB-ILDN under the conditions examined here. Therefore, CHARMM36m was used for all subsequent simulations and analyses.

### Necessity of dimeric-state simulations

The previous study investigated NUDT15 in its monomeric state and provided structural and dynamical insights based on simulations of the monomer.^5^ However, because NUDT15 is known to function as a dimer, it is important to determine whether simulations of the monomeric state adequately represent its structural equilibrium. We therefore examined whether the dimeric state is more suitable than the monomeric state for MD simulations by independently simulating chains A and B of NUDT15 as monomers, starting from the crystal structure (PDB ID: 5BON).

Backbone RMSD analysis showed that the monomeric simulations deviated substantially more from the reference crystal structure than the dimeric simulation (**Figure 3**). This trend was observed for monomeric models derived from independently from both chain A and chain B. The mean backbone RMSDs of the monomeric systems were significantly higher than those of the corresponding chains in the dimeric system, indicating that removal of the dimer interface destabilized the overall structure of NUDT15.

**Figure 3.**
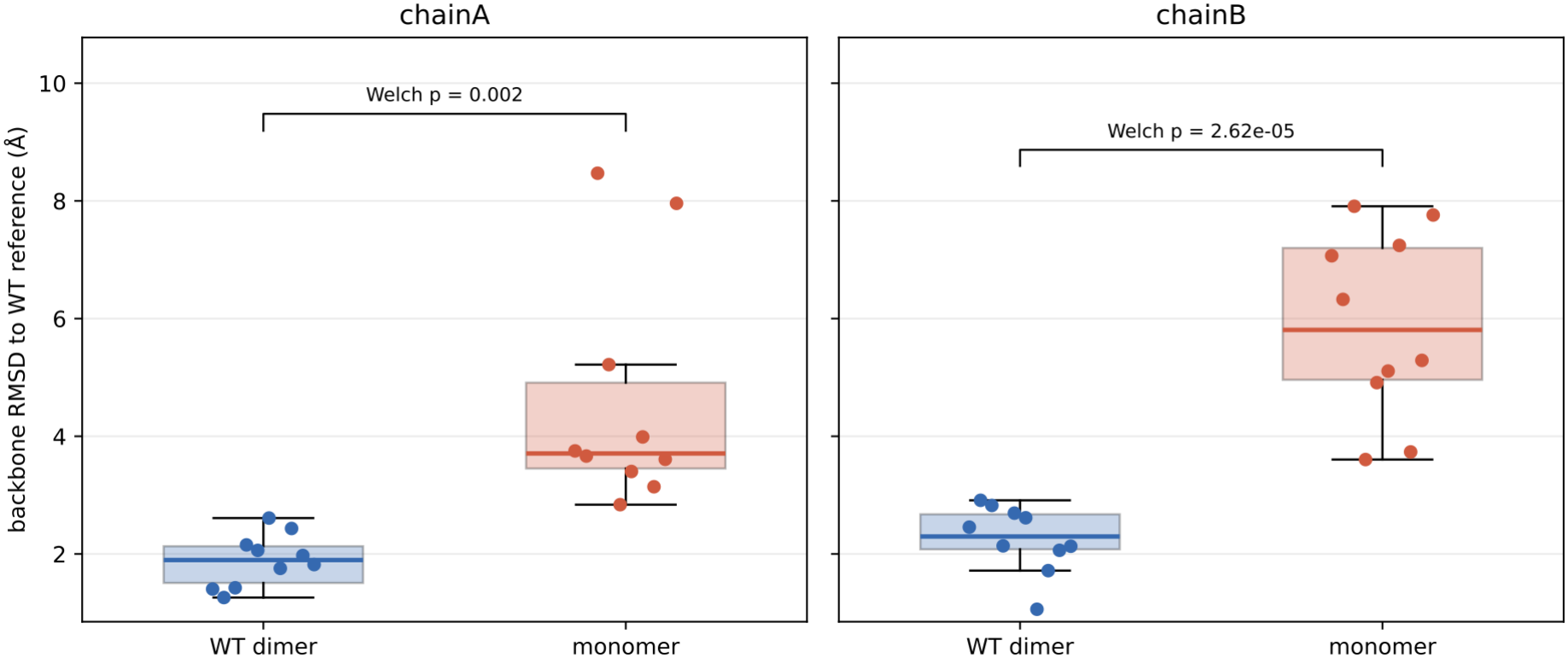
Backbone RMSD relative to the energy-minimized crystal structure (PDB ID: 5BON) for WT dimer and monomeric model. In the box plot, the bold horizontal line indicates the mean, and the error bars indicate standard error (n = 10). The Welch’s t-test was used to assess whether the mean RMSD differed significantly between dimeric and monomeric models. Because the monomeric simulations were initiated independently from Chain A or Chain B, the corresponding results are shown in the left and right panels, respectively.

Comparison of the RMSF profiles revealed systematically greater fluctuations in the monomeric simulations, with particularly pronounced increases in the C-terminal region (**Figure S2**). Because the C-terminal region contributes to the dimer interface, monomeric simulations may overestimate structural fluctuations in this region. Consistent with this interpretation, visual inspection of the trajectories showed that the C-terminal region became highly unstable and underwent substantial structural disruption (**Figure S3**).

Taken together, these results indicate that simulations of the dimeric state are more appropriate for characterizing the structural dynamics of NUDT15 than simulations of the monomeric state.

### Contact analysis to identify residues affecting structural stability

To elucidate how the R139C mutation affects structural stability in a dimeric state, we performed contact analysis to identify residues whose interactions were altered by the mutation. A contact between two residues was defined as the presence of at least one pair of heavy atoms, including side-chain atoms, within 4.5 Å of each other. Contact occupancy was defined as the fraction of MD frames in which a given contact was present. **Figure 4** shows the differences in contact occupancies between WT and the R139C dimer. Both gains and losses of residue–residue contacts were observed.

**Figure 4.**
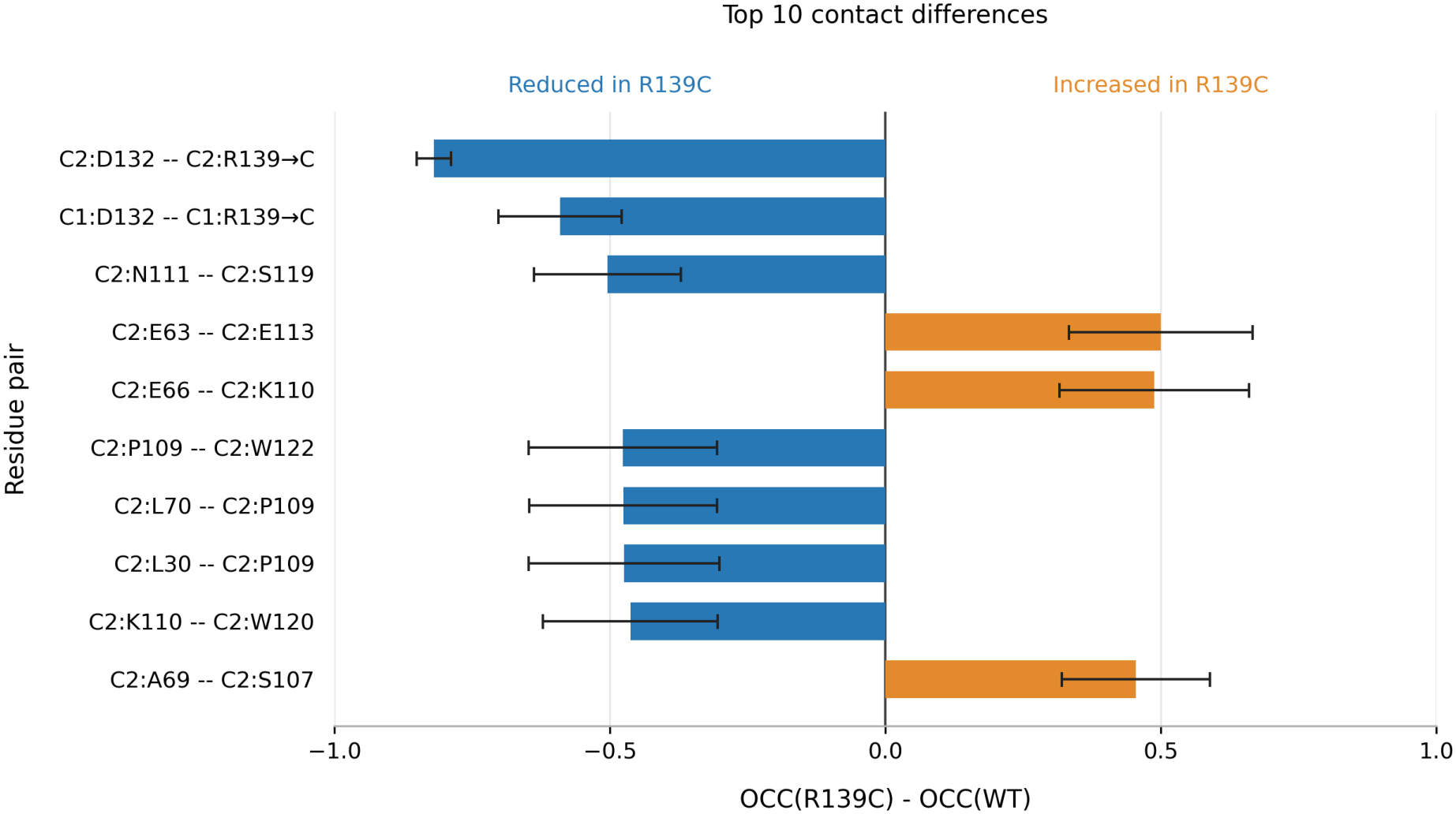
Top 10 residue-contact occupancy differences between WT and R139C NUDT15 at 298 K. Contacts are ranked by the absolute difference in mean occupancy across ten independent trajectories. Error bars indicate the standard error of the difference in mean occupancy. Blue bars indicate contacts reduced in R139C, and orange bars indicate contacts increased in R139C. C1 and C2 identify the two protomers (Chain A and B); R139→C denotes the mutation site.

Among the contacts gained in R139C (red bars in **Figure 4**), the increased E63-E113 contact was mediated by Mg ion. The increased contact between E66 and K110 was attributed to a rearrangement of E66, which originally interacted with Mg ion. This rearrangement brought E66 into contact with the spatially distant residue K110 and appeared to result from the loss of contacts within an interaction core depicted in **Figure 5**.

**Figure 5.**
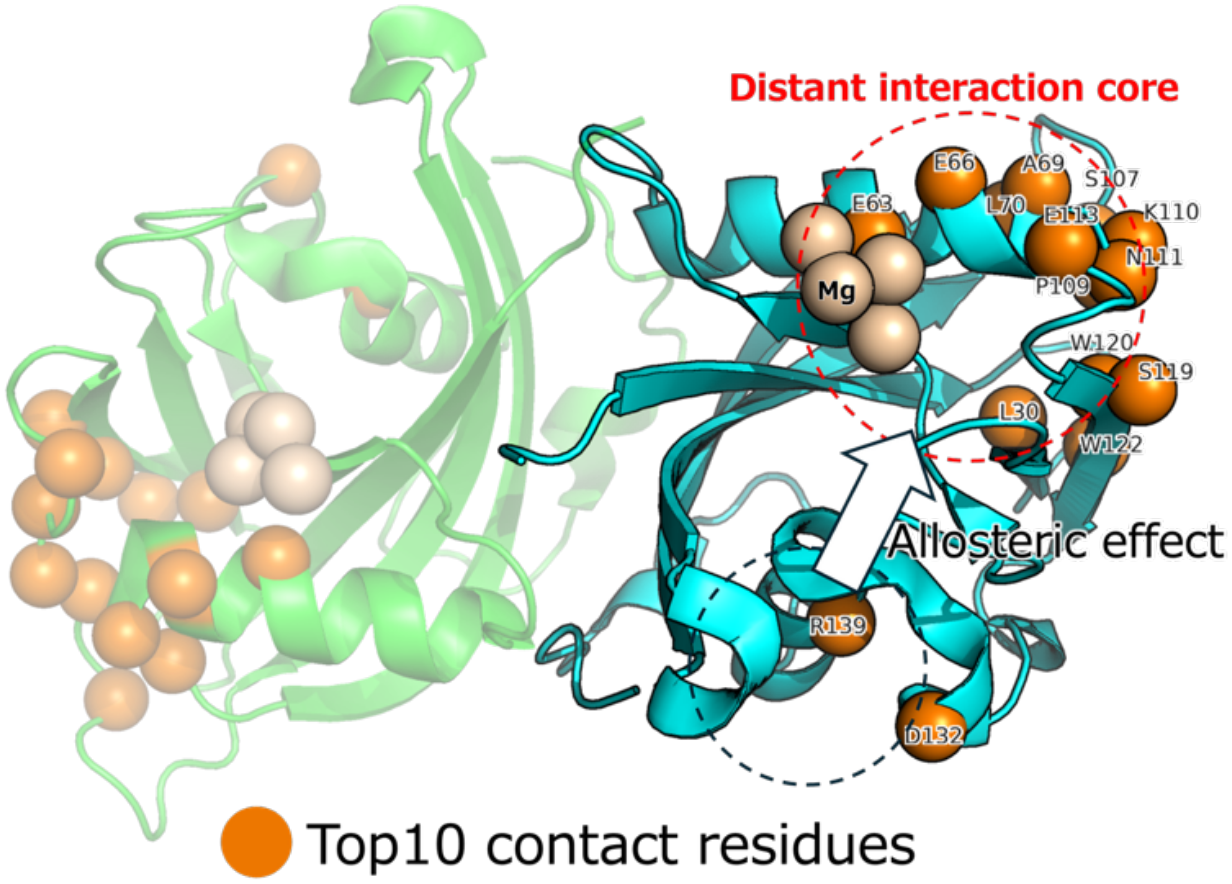
Contact residues mapped onto the crystal structure of dimeric NUDT15 (PDB ID: 5BON). The orange spheres indicate Cα atoms of contact residues. The red dotted circle is a distant interaction core from R139.

We next focused on contact losses, which are particularly relevant to the present study. The two largest decreases in contact occupancy involved D132-R139C. These changes were expected because replacement of R139 with cysteine directly disrupts contacts involving residue 139 that are present in the WT crystal structure. More importantly, the other residue pairs showing substantial contact loss were located around the scaffold of the active site and were spatially distant from the R139C mutation site (red dashed circle in **Figure 5**). This observation suggests that the R139C mutation perturbs interactions between residues distant from the mutation site, thereby reducing the structural stability demonstrated in Table 2. Consistent with this interpretation, a previous deep mutational scanning study of NUDT15 showed that mutations at residues involved in these loss contacts are deleterious to abundance scores^21^.

**Table 2.** Comparison of melting temperatures (Tm) between NUDT15 WT and R139C proteins.

| Variant | T<sub>m</sub> [℃] ± SE |
|---|---|
| WT | 57.88±0.08 |
| R139C | 48.25±0.09 |

It is noteworthy that both contact losses and gains were observed mainly in chain B (C2) (**Figure S4**). This finding suggests that the two chain within the NUDT15 dimer may exhibit distinct equilibrium fluctuations. Indeed, asymmetric behavior between protomers has also been reported for other dimeric enzymes.^22–25^

We also analyzed temperature-induced changes in contact occupancy (**Figure S5**). Across the residue pairs, we observed that changes in contact occupancy from 298 to 350 K were concentrated near zero in both WT and R139C. The R139C distribution extended further toward negative values, indicating that some contacts showed larger decreases in occupancy upon heating in R139C than in WT. This is also consistent with the experimental observation that R139C has lower stability than WT (**Table 2**).

### The structural disruption on active site: R139C reduces enzymatic activity at a high temperature

As described above, our experiments showed that the enzymatic activity of WT and R139C were comparable at a physiological temperature, whereas R139C exhibited lower enzymatic activity than WT at high temperature. To investigate the molecular mechanism underlying this difference, we performed MD simulations at 298 K and 350 K and analyzed the resulting trajectories. In particular, we calculated the RMSD of the active site (See Materials and Methods) to evaluate its structural stability at different temperatures. To facilitate the detection of structural differences between WT and R139C, we used a higher temperature in the MD simulations than that used in the enzymatic activity assay experiment. **Figure 6** shows the RMSDs for the active site at 298 K and 350 K.

**Figure 6.**
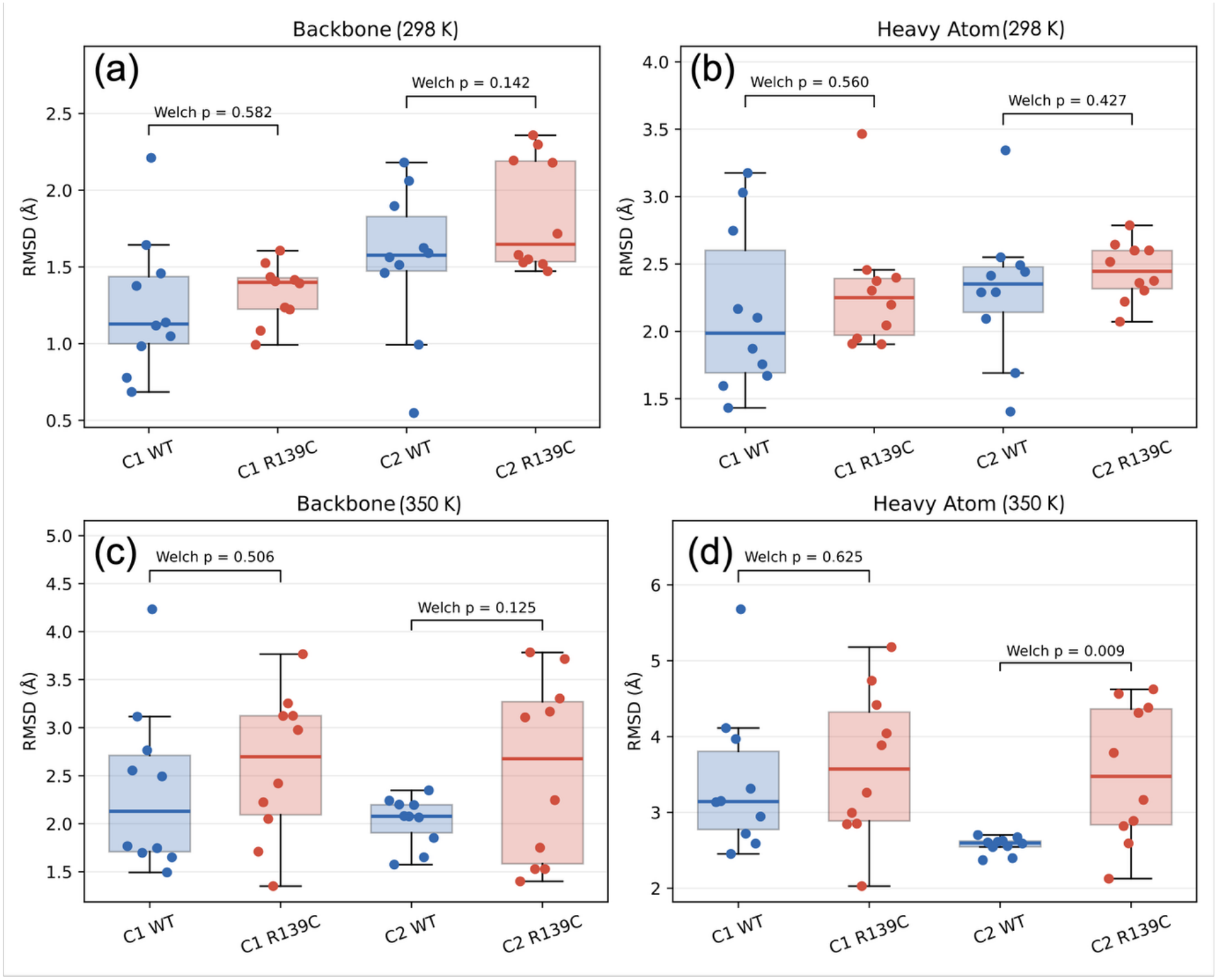
RMSD for the active site at 298 K (Upper panels) and at 350 K (Lower panels). (a, c) backbone RMSD, (b, d) heavy atom RMSD. The mean RMSD was calculated for Chain A (C1) and Chain B (C2) of the dimeric model. Colored dots are individual mean RMSD values from each independent trajectory. The colored horizontal line inside each box indicates the median RMSD and 25^th^-75^th^ percentiles; whiskers extend to 1.5 × IQR.

At 298K, the mean RMSD of R139C were slightly higher than those of WT for both the backbone and heavy-atom RMSD; however, the differences were not statistically significant according to Welch’s t-test (**Figure 6a**,**b**). This result is consistent with our experimental observation that WT and R139C exhibited comparable enzymatic activities at physiological temperature.

At 350 K, the difference between WT and R139C became more pronounced than at 298K (**Figure 6c**,**d**). In particular, the mean heavy-atom RMSD of chain B was significantly higher in R139C than in WT (**Figure 6d**). Because heavy-atom RMSD reflects changes in both backbone and side-chain conformations, this result suggests that R139C causes greater structural perturbation of the active site at elevated temperature. This observation is also consistent with our experimental finding that WT exhibited significantly higher enzymatic activity than R139C at high temperature.

Taken together, these results suggest that the reduced enzymatic activity of R139C at high temperature is associated with increased structural disruption of the NUDT15 active site.

### Conclusion

In this study, we investigated the molecular mechanism underlying the reduced structural stability and enzymatic activity of the NUDT15 R139C variant by combining biochemical experiments with atomistic MD simulations. Experimental analyses showed that R139C has lower thermal stability than WT and exhibits a marked reduction in enzymatic activity at elevated temperatures, whereas the activities of WT and R139C are comparable at lower temperatures. These results indicate that the functional defect of R139C is strongly associated with its temperature-dependent structural instability.

To characterize this instability at the molecular level, we established a dimeric MD model of NUDT15 and showed that the dimeric state provides a more appropriate representation of NUDT15 structural dynamics than the monomeric state. Contact analysis further revealed that the R139C mutation perturbs not only interactions involving residue 139 itself but also residue–residue contacts located around the active-site scaffold and spatially distant from the mutation site.

Moreover, active-site RMSD analysis showed that structural perturbation of the active site becomes more pronounced in R139C at elevated temperature, particularly when side-chain conformations are taken into account.

Taken together, these findings suggest that the R139C mutation propagates structural perturbations from the mutation site to distant regions of the protein, leading to destabilization of the active site and reduced enzymatic activity at high temperature. Our study therefore provides an atomistic framework for understanding how the clinically important R139C variant compromises the structural stability and function of NUDT15. These findings support an allosteric mechanism in which the R139C mutation perturbs a distant interaction network connected to the active site, thereby reducing the structural stability and function of NUDT15.

## Dataset Availability

The data and simulation files supporting the findings of this study will be made publicly available through Zenodo and GitHub. The deposited files will include the initial structures and topology files used for the MD simulations, together with the input files required to reproduce the simulations and analyses. The corresponding repository links and accession information will be provided in a revised version of this manuscript.

## Acknowledgements

This work was supported by AKPS (All Kitasato Project Study) project (Project number J2025). The computations were carried out using the computer resources offered by the Research Institute for Information Technology, Kyushu University.

## Author contributions

T.M., Y.S, M.O. and S.I. conceived the idea and designed the research. T.M. performed the computational analyses. S.I. supervised computational analyses and performed analyses. K.N. performed all wet-lab experiments. T.M., K.N., Y.K., Y.S., M.O., and S.I. analyzed the data. T.M., M.O., Y.S., and S.I. wrote the manuscript.

## Supplementary Information

Supplementary Information is provided as a separate file.

## Corresponding authors

Correspondence to Y.S., M.O., or S.I.

