## Supporting Information for "R139C Triggers Long-Range Destabilization of NUDT15"

E-mail: iida.shinji@kitasato-u.ac.jp, saito.yutaka@kitasato-u.ac.jp, okuwakim@pharm.kitasato-u.ac.jp

Table S1. Native contact analysis of the WT and R139C NUDT15. The values ranging from 0 to 1.0 are presented as the mean native contact over trajectories ± standard error (n=10).

| | WT | R139C |
| --- | --- | --- |
| Amber-based model | $0.9921 \pm 0.0009$ | $0.9924 \pm 0.0009$ |
| CHARMM-based model | $0.9692 \pm 0.0045$ | $0.9651 \pm 0.0033$ |

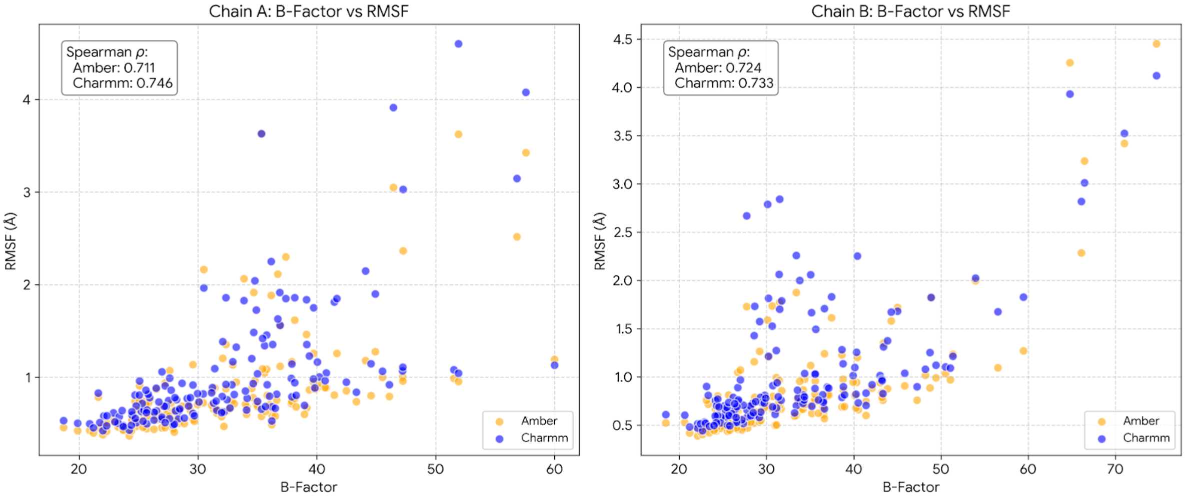


**Figure S1.** The correlation between B-factors and RMSF. Left: comparison between the AMBER-based and CHARMM-based force fields for chain A evaluated using Spearman’s rank correlation coefficient. Right: corresponding comparison for chain B.

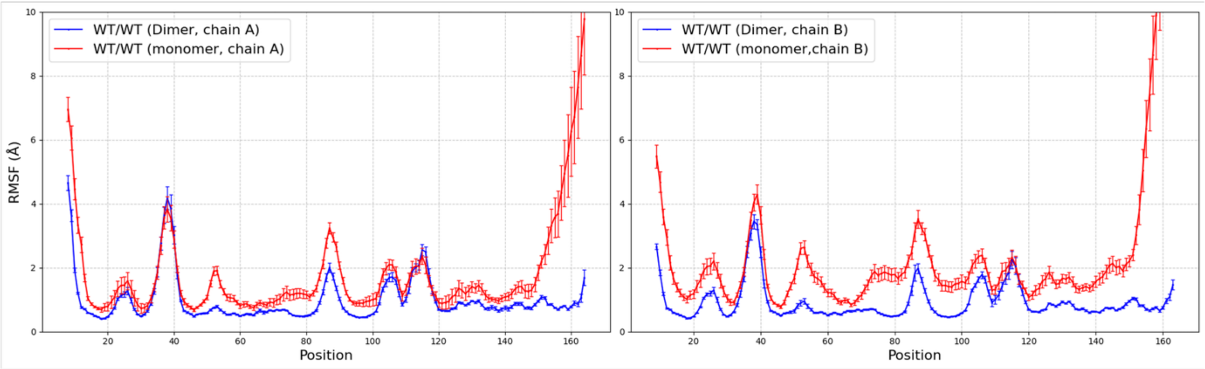


**Figure S2.** The comparison of RMSF between the monomeric and dimeric models of NUDT15. The left panel shows the comparison between chain A of the dimer and chain A of the monomer, while the right panel shows the comparison between chain B of the dimer and chain B of the monomer. The solid lines and the error bars represent the mean RMSFs of amino-acid positions and the standard error across 10 trajectories, respectively.

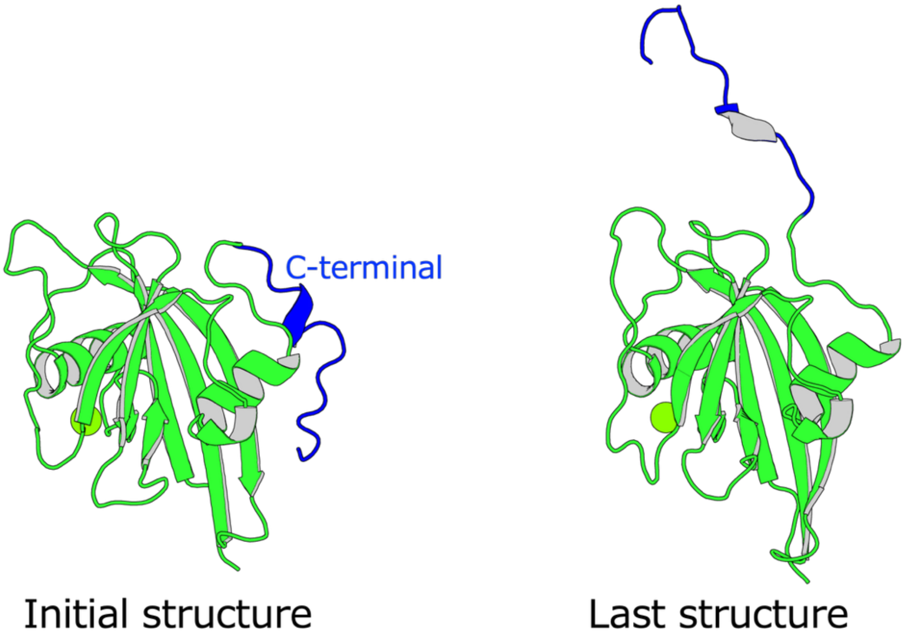


**Figure S3.** The comparison between the initial structure and the last structure sampled in a MD simulation of a monomeric NUDT15. During the simulation, the C-terminal region exhibited large fluctuations, indicating structural destabilization.

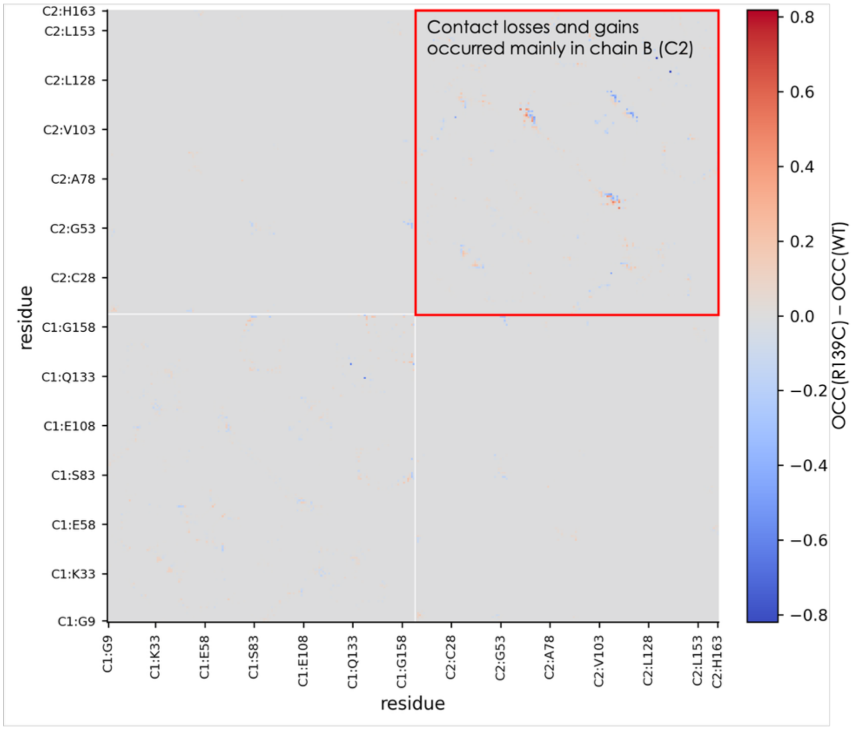


**Figure S4.** Differences in contact occupancy between WT and R139C at 298 K. Each matrix element represents $OCC(R139C) - OCC(WT)$, averaged across ten independent trajectories. Positive and negative values indicate contacts increased and reduced in R139C, respectively.

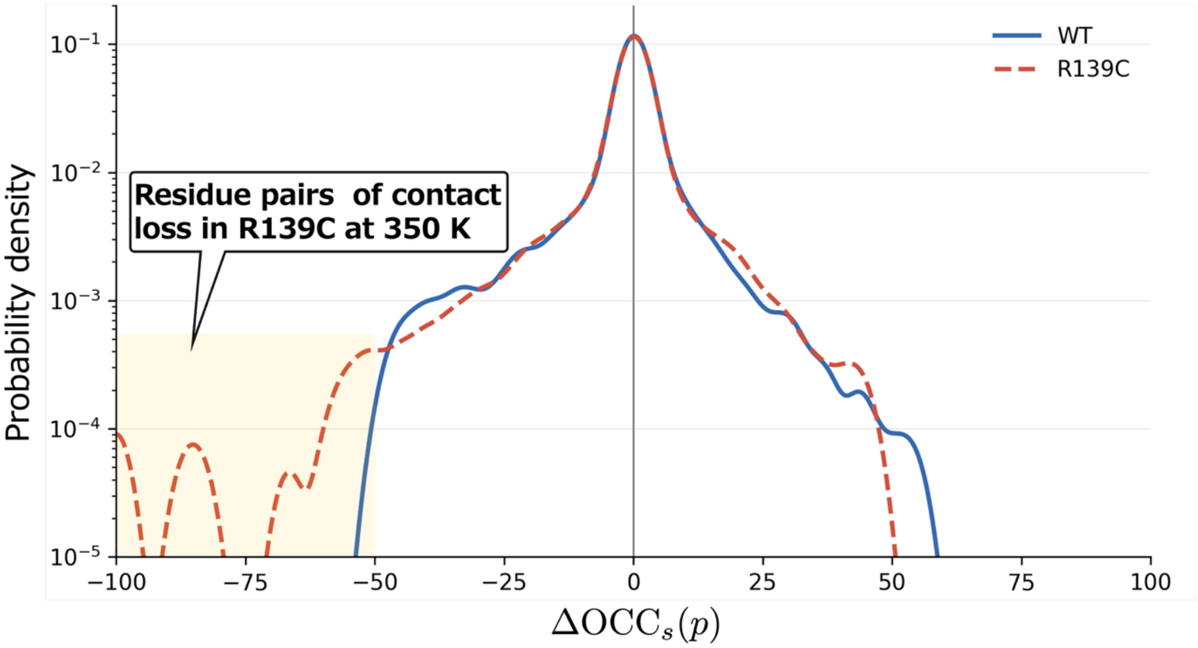


**Figure S5.** Distribution of temperature-induced changes in contact occupancy. For each of the 3,530 residue pairs, the contact occupancy at 298 K was subtracted from that at 350 K, separately for WT and R139C. Negative values indicate lower contact occupancy at 350 K.

### Conformational sampling consistency

The conformational sampling around the Mg-binding region was assessed by comparing independent trajectory subsets in principal-component space (Table S2). Mean Jensen–Shannon (JS) distances ranged from approximately 0.16 to 0.37 for PC1 and PC2, indicating overlapping but non-identical conformational distributions. The WT monomer simulations at 300 K showed comparatively small JS distances for both components, whereas larger values were observed for WT dimer PC1 at 298 K and for R139C dimer and WT dimer PC2 at 298 and 350 K, respectively, suggesting that the reproducibility of conformational sampling differed between PC1 and PC2.

As a reference, two equal-variance Gaussian distributions separated by one standard deviation have a JS distance of 0.333. Most observed mean JS distances were at or below this value, consistent with overlap between the conformational distributions sampled by independent trajectory subsets. This Gaussian comparison provides an approximate scale for overlap.

Table S2. Mean JS distances between conformational distributions obtained from independent trajectory subsets projected onto the first and second principal components (PC1 and PC2) of the Cα coordinates of residues surrounding the Mg-binding site.

| | Mean JS distance | |
| --- | --- | --- |
| | PC1 | PC2 |
| WT-WT (298K) | 0.365 | 0.264 |
| R139C-R139C(298K) | 0.267 | 0.322 |
| WT (Chain A monomer, 300K) | 0.224 | 0.209 |
| WT (Chain B monomer, 300K) | 0.223 | 0.161 |
| WT-WT (350K) | 0.295 | 0.316 |
| R139C-R139C(350K) | 0.315 | 0.304 |
